# One Binding Site, Two Diastereomers: Structural Insights into the Gating Loop of Methionine Adenosyltransferases

**DOI:** 10.64898/2026.12.08.772178

**Authors:** Lukas Gericke, Marlena Bolz, Philipp Germer, Emely Jockmann, Max Häussler, Peer Lukat, Kalle Kind, Joachim Brenneisen, Adelheid Nagel, Jürgen Pleiss, Wulf Blankenfeldt, Jennifer N. Andexer

## Abstract

*S*-Adenosyl-L-methionine is a key cofactor in many enzymatic reactions. Its chemical diversity can be further expanded by substituting the sulfonium methyl group with other alkyl groups or by exchanging the adenosine moiety with alternative nucleobases. *S*-Adenosylmethionine diastereomers are a less investigated class of cofactor analogues, potentially offering a strategy for orthogonal pathways. Here, we investigate the influence of the methionine α-carbon stereogenic centre on substrate acceptance by methionine adenosyltransferases. Ten enzymes from all three domains of life were screened for their acceptance of L- and D-methionine by comparing relative 5′-methylthioadenosine formation after 20 h. The enzymes showed considerable differences in their acceptance of D-methionine, with the enzyme from *Ureaplasma urealyticum* being the only candidate with higher product formation from D-methionine than from L-methionine under the investigated conditions. Replacing a hydrophobic residue in the active site gating loop with alanine in enzymes from *Homo sapiens, Escherichia coli*, and *Methanocaldococcus jannaschii* substantially reduced relative product formation from D-methionine. Crystal structures of the enzymes from *Thermococcus kodakarensis* and *Escherichia coli* (I103A variant) in complex with the corresponding *S*-adenosylmethionine diastereomers revealed different gating-loop conformations despite similar product binding modes. In particular, the gating loop remained open or partially disordered in complexes with *S*-adenosyl-D-methionine, providing a structural rationale for the observed differences in D-methionine acceptance. Together, these findings highlight the importance of the gating loop in stereochemical substrate recognition by methionine adenosyltransferases.

## Introduction

*S*-Adenosyl-L-methionine (SAM, AdoMet) is a versatile enzyme cofactor involved in numerous enzymatic reactions, including methylation, polyamine synthesis, and radical rearrangements.^[1–4]^ Depending on the enzyme, SAM can act as an electrophilic methyl donor, a source of radicals, or, in rare cases, as a nucleophile.^[3,5]^ Methylation reactions are highly sought-after, as they play a key role in drug design and epigenetic regulation. SAM-dependent methyltransferases (MTs) allow chemo-, stereo- and regioselective methylation of *O, N, S, C*, halide, and *P* atoms in highly complex molecules, making them a promising tool for application in pharmaceutical industry and research. SAM analogues add to the broad spectrum of SAM-dependent reactions. For instance, alkyl analogues have been used to transfer larger alkyl chains.^[4,6–8]^ Nucleobase analogues can be utilised in adenosylation reactions catalysed by radical SAM enzymes.^[9]^ Furthermore, some analogues of SAM have been shown to be more stable: methionyl analogues can prevent degradation to 5′-methylthioadenosine (MTA) and homoserine lactone by disabling the intramolecular attack of the carboxy group, thereby preventing cyclisation.^[4,8,10,11]^ Replacing sulfur by selenium or tellurium impedes the epimerisation of the sulfonium centre, and additionally tellurium analogues are not prone to intramolecular cyclisation.^[12]^ Investigating SAM-dependent enzymes with SAM analogues leads to a better understanding of cofactor binding and reaction mechanism.^[4]^ The design of enzymes selectively binding SAM analogues is a strategy to develop orthogonal systems, for example for the investigation of MTs.^[8,13]^

SAM diastereomers can be considered an additional group of SAM analogues: in total, SAM contains six stereocentres of which four are defined by the D-ribose of the adenosyl moiety. The sulfonium holding the activated methyl group is *S-*configured and prone to epimerisation over time.^[14]^ The *R*-configured sulfonium diastereomer is generally regarded as an inhibitor of MTs,^[2,15]^ with only a few exceptions.^[16,17]^ In vitro studies and experiments in archaea on SAM hydrolases showed stereoselective degradation of sulfonium epimerised (*R*_S_,*S*_Cα_)-SAM, ^1^ suggesting a salvage pathway that prevents metabolic inhibition by the epimerised cofactor.^[18]^ The sixth stereocentre is located at the α-carbon of the L-methionyl moiety and is not altered during SAM formation, leading to *S*-configuration. In early studies, various MTs have been tested for diastereomer acceptance. The use of the D-Met-derived SAM analogue (*S,R*)-SAM (or “D-SAM”) has also been tested, showing that some, but not all MTs only accept the naturally occurring L-Met-derived (*S,S*)-SAM.^[19]^ We became interested in (*S,R*)-SAM (or analogues) for two reasons: a) the potential of SAM building blocks with an inverted configuration at the C_α_ atom as an option for orthogonal systems; and b) the possibility to use racemic mixtures of methionine analogues in biocatalytic reactions without losing the “wrong” enantiomer. A broad panel of SAM-utilising enzymes, including *O*-, *N*-, and *C*-MTs, accept (*S,R*)-SAM, although this is not observed for all enzymes.^[20,21]^

In addition to chemical synthesis and halide methyltransferases (HMTs),^[22]^ SAM and SAM analogues can be accessed through methionine adenosyl transferases (MAT).^[23,24]^ MAT enzymes catalyse the condensation of L-methionine (L-Met) with ATP under triphosphate elimination and subsequent triphosphate cleavage (Figure 1A). The MAT reaction is described as producing the (*S,S*) diastereomer (with *S*-configuration at the sulfonium ion) from L-Met.^[16]^ Active site residues are highly conserved, especially between eukaryotic and bacterial MATs. Archaeal MATs are evolutionary slightly more distinct (Figure 1C) and contain some alterations, albeit possessing a similar active site architecture (Figure S1).^[23,25]^ The active sites are located at the interface of two monomers, as illustrated for the enzyme from *Escherichia coli* (*Ec*MAT, Figure 1B).^[23]^ All MATs contain a highly flexible gating loop region suggested to function as a lid during catalysis. Crystal structures of various MATs show the gating loop in a closed position when the substrate is bound, and a distorted gating loop in the absence of substrate.^[23]^ Nevertheless, the exact role of this gating loop remains unknown. It is considered to exhibit random movements, correlating with temperature.^[26]^ Among the differences between eukaryotic/ bacterial and archaeal MATs is the use of histidine instead of glutamine for Met recognition, as well as leucine instead of isoleucine in the gating loop.

**Figure 1.**
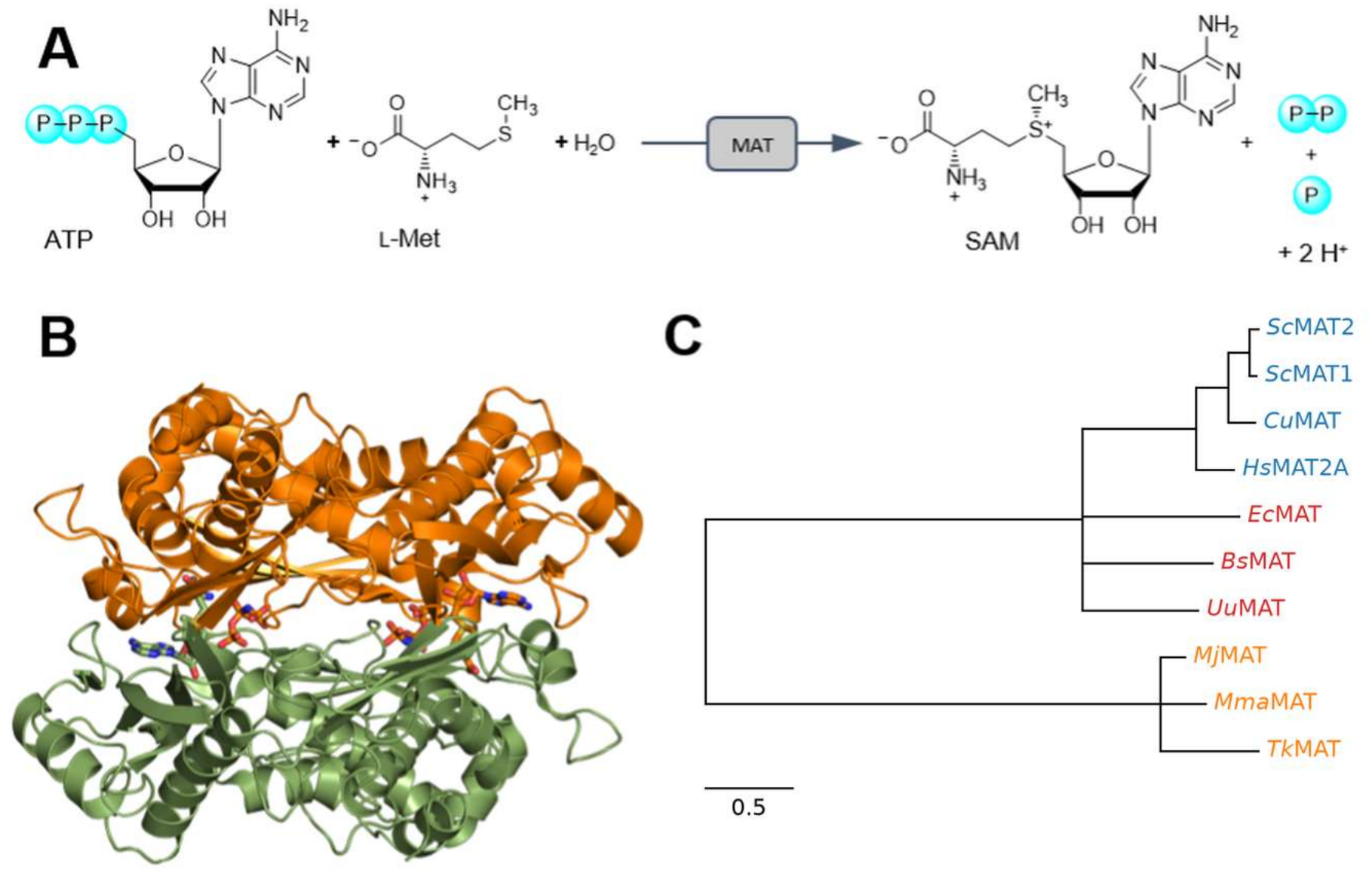
Overview of MAT-catalysed SAM formation, *Ec*MAT structure, and phylogenetic distribution of the MATs investigated in this study. (A) (*S*,S)-SAM is synthesised by MAT from ATP and L-Met. The triphosphate chain is cleaved to yield pyrophosphate and phosphate. (B) Structure of *Ec*MAT (PDB 1rg9).^[34]^ MAT monomers form disk-like structures, and the functional subunit of *Ec*MAT is the homodimer. Two active sites are found in one homodimer and are localised at the dimer interface. (C) Maximum-likelihood phylogenetic tree of the MATs investigated in this study, covering all three domains of life. Bacteria: red; Archaea: orange; Eukaryota: blue. The tree is midpoint-rooted, and branches with bootstrap support below 95% were collapsed. Scale bar: 0.5 amino acid substitutions per site.

MATs are present in nearly all known organisms, resulting in an enormous natural sequence space. In particular archaeal MATs, but also the human MAT isoenzyme *Hs*MAT2A^[27]^ have been shown to be more promiscuous and therefore particularly suited for analogue supply.^[25,28,29]^ Enzyme engineering has further expanded the reaction scope of MATs, accommodating enlarged alkyl chains or alternative nucleobases.^[6,10,30]^ The natural range of MATs also includes D-Met-derived SAM species.^[20,21,31,32]^ For example, the biosynthesis of *S*-adenosyl-D-methionine [(*S,R*)-SAM] using D-Met and ATP as starting materials has been reported in *Candida utilis*, indicating that MAT catalysed formation of this diastereomer is possible.^[33]^ For our previous study using (*S,R*)-SAM with different SAM-dependent enzymes, we tested MATs from different organisms for the production of (*S,R*)-SAM, with varying success. This, in combination with data from literature,^[32,33]^ led to the present study investigating MATs from all three domains of life for their ability to produce (*S,R*)-SAM from D-Met. The structural analysis of MAT (variants) from *E. coli* and *T. kodakarensis* shows that both SAM diastereomers share the same binding pattern, which is made possible by a torsion of the methionine side chain in (*S,R*)-SAM compared to (*S,S*)-SAM. The MAT gating loop, however, behaves differently depending on which compound is bound; also, gating loop variants show substantially reduced ability to convert D-Met.

## Results and Discussion

### MATs show differences in D-methionine acceptance

Ten MATs from different domains of life were selected for this study: four eukaryotic, three bacterial, and three archaeal enzymes (Table S3). A multiple sequence alignment (Figure S2) showed that eukaryotic and bacterial MATs share high sequence similarity, whereas archaeal MATs differ substantially, as previously described.^[28]^ For instance, sequence identity between the archaeal *Tk*MAT and the bacterial *Ec*MAT is only 22%, while *Ec*MAT shares 58% identity with the eukaryotic *Hs*MAT2A (Figure S3). This divergence is reflected in the phylogenetic tree, where the archaeal MATs are separated from the bacterial and eukaryotic ones (Figure 1C).

All MAT enzymes were heterologously produced in *E. coli* and purified by affinity chromatography. MAT activity was assayed after 20 h with ATP and either D-Met or L-Met, and SAM formation was assessed indirectly via the degradation product 5′-methylthioadenosine (MTA) using HPLC (Figure S4). Relative MTA formation was calculated for each enzyme as the ratio of integrated MTA peak areas from the D-Met and L-Met reactions (Figure 2B). All tested MATs showed MTA formation with L-Met, indicating activity. *Sc*MAT1, *Mma*MAT, *Sc*MAT2 and *Bs*MAT showed little or no MTA formation with D-Met. In contrast, *Ec*MAT, *Mj*MAT, *Tk*MAT, *Hs*MAT2A and *Cu*MAT exhibited considerable relative MTA formation with D-Met. After 20 h, *Uu*MAT was the only enzyme showing higher MTA formation with D-Met than with L-Met. This may be related to the allosteric inhibition described for this enzyme by (S,S)-SAM,^[35]^ which is formed from L-Met but not from D-Met.

**Figure 2.**
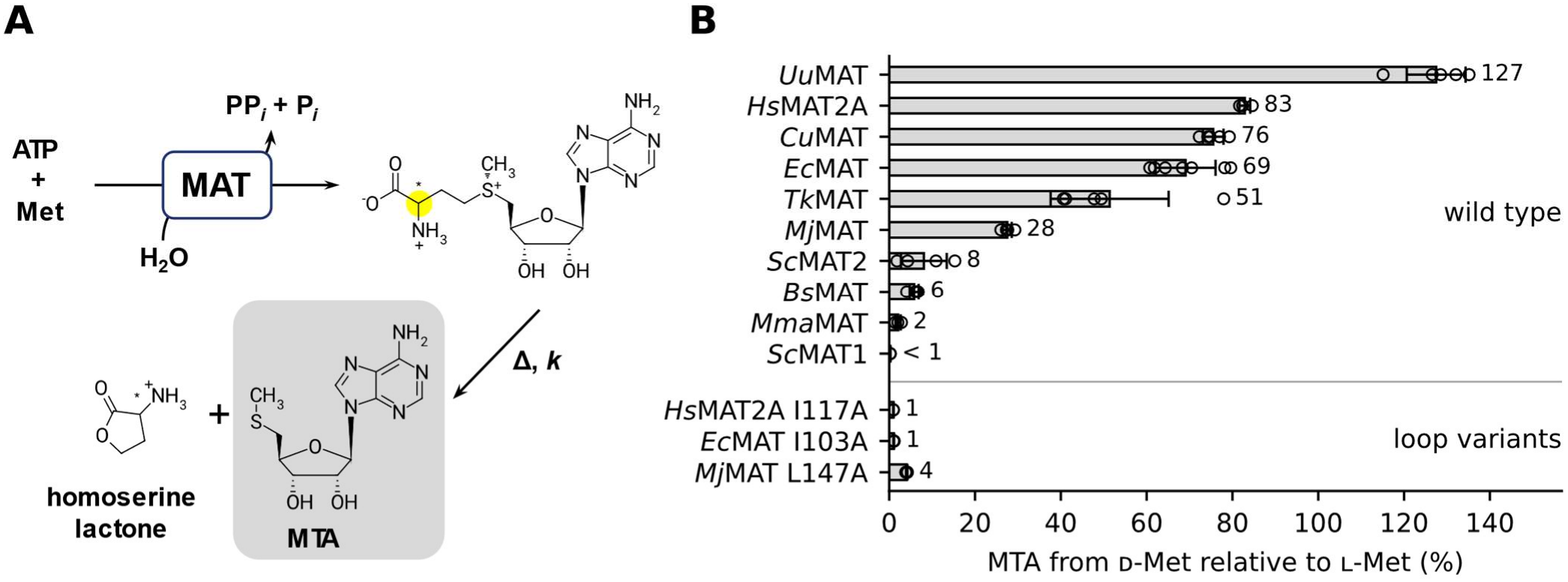
(A) MAT activity was determined after 20 h by analysing the formation of MTA formed by the spontaneous degradation of SAM (the stereocentre with *R*- or *S*-configuration is highlighted in yellow). (B) Relative MTA formation from D-Met compared to L-Met after 20 h, calculated from the integrated MTA peak areas of separate reactions within the same set of experiments. MTA formation from L-Met was set to 100% for each enzyme. Wild-type MATs are shown at the top, and the gating loop variants at the bottom. Bars show mean ± standard deviation; circles individual reactions; numbers next to the bars show the mean. *Uu*MAT is the only MAT showing higher MTA formation from D-Met than from L-Met in the experiment. *Sc*MAT1 and the three gating loop variants show almost no MTA production with D-Met under the tested conditions.

### A gating loop residue influences D-methionine conversion

In addition to the wildtype enzyme, the *Hs*MAT2A variant I117A was tested. I117 is an active site residue involved in hydrophobic contact with the methyl group of methionine and is part of the active site gating loop. The I117A variant was designed to support the synthesis of bulky alkyl SAM analogues by providing more space.^[36]^ Compared with the wildtype, the variant was less active with L-Met; nevertheless, it still retained about a third of the wildtype’s MTA formation from L-Met after 20 h (Figure S5). It was expected that the larger active site of the I117A variant would not affect the acceptance of either L-Met or D-Met. To our surprise, the *Hs*MAT2A I117A variant showed strongly reduced relative MTA formation with D-Met (1% compared with 83% for the wildtype, Figure 2B). We generated the corresponding variant of *Ec*MAT, I103A, by site-directed mutagenesis. The variant showed similar conversion to the wildtype for L-Met (Figure S5), and the same behaviour in relative MTA formation (1% with D-Met, compared with 69% for the wildtype; Figure 2B). Also, the analogous archaeal *Mj*MAT L147A^[6]^ produced similar results with relative MTA formation of 4% with D-Met, compared with 28% for the wildtype (Figure 2B). These data suggest an important role of this hydrophobic side chain in Met recognition and potentially active site assembly by loop position (chromatograms of enzyme variants and controls are shown in Figure S4).

### Crystal structures of *Tk*MAT reveal interesting gating loop behaviour

To gain insight into differences in the binding modes of SAM derived from L- or D-Met in the active site of MATs and to understand the structural basis of D-Met acceptance, *Tk*MAT and the *Ec*MAT variant I103A were each crystallised in the presence of either Met enantiomer and adenosine 5’-(β,γ-imido)triphosphate (APPNP) (**Fehler! Verweisquelle konnte nicht gefunden werden**.)**Fehler! Verweisquelle konnte nicht gefunden werden**.. APPNP is an ATP analogue that allows SAM formation while preventing the subsequent hydrolysis of the resulting imidotriphosphate and consequently, product release.

*Tk*MAT crystallised in space group C2 with one homotetramer, consisting of two homodimers, in the asymmetric unit, yielding diffraction data between 2.1 (co-crystallisation with D-Met and APPNP) and 2.7 Å (co-crystallisation with L-Met and APPNP) resolution. Full data collection and refinement statistics are provided in Table S1.

One of the four independent active sites was found to bind (*S,S*)-SAM and PPNP in the crystal obtained in the presence of L-Met and APPNP. ^[37]^ Two active sites contained only PPNP, whereas the fourth active site was empty. In addition, we observed several Mg^2+^ and K^+^ cations bound to the protein. Together, this demonstrates that the enzyme was active during the crystallisation process and suggests that the binding affinity of the reaction product (*S,S*)-SAM is relatively low despite the presence of PPNP.

Similarly, two active sites contained (*S,R*)-SAM and all four active sites bound PPNP in crystals obtained in the presence of D-Met and APPNP. When both complexes are superimposed, they show very high similarity, with the exception of the gating loop (residues 141 to 156): whereas it adopts the same open conformation as in the apo structure of *Tk*MAT (PDB 4l4q)^[38]^ in the (*S,R*)-SAM complex, it moves to a closed position in the complex with (*S,S*)-SAM (Figure 3A).

**Figure 3.**
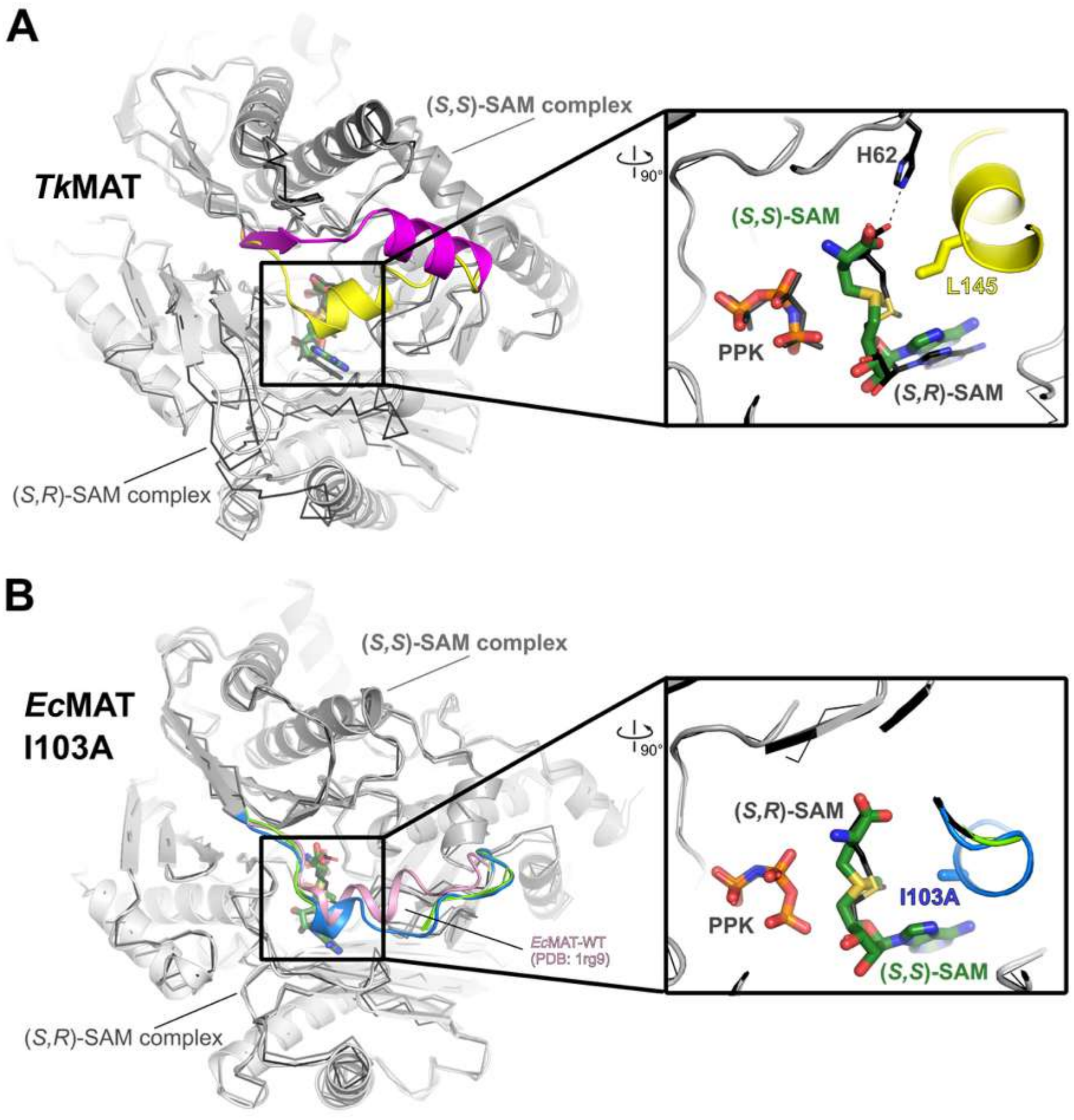
Binding of (*S,S*)- and (*S,R*)-SAM to *Tk*MAT and *Ec*MAT I103A. (A) In *Tk*MAT, binding of (*S,S*)-SAM leads to closing of the gating loop (yellow), whereas it remains in an open conformation in the complex with (*S,R*)-SAM (magenta). The magnified insert shows details of the ligand binding site, revealing that (*S,S*)- and (*S,R*)-SAM bind in similar conformations. This leads to a steric conflict with L145 of the gating loop in the (*S,R*)-SAM complex, explaining why it cannot adopt a closed conformation. (B) In *Ec*MAT I103A, (*S,S*)- and (*S,R*)-SAM show comparable binding modes as well, but here, the potential clash with the equivalent position 103 of the gating loop leads to partial disorder in the (*S,R*)-SAM complex (green), whereas a half-closed conformation is achieved in the complex with (*S,S*)-SAM. The position of the closed gating loop in the (*S,S*)-SAM complex of wildtype *Ec*MAT (PDB ID 1rg9) is shown in pink.

Surprisingly, despite the inverted stereocentre at C_α_ of the methionyl moiety and despite the closed versus open conformation of the gating loop, (*S,S*)-SAM and (*S,R*)-SAM occupy very similar positions with similar orientations of the α-amino carboxylate of the methionine segment. (*S,R*)-SAM achieves this by adopting different torsion angles in the methionyl moiety, which leads to the formation of a hydrogen bond to H62 (2.8 Å distance) that is less established in the (*S,S*)-SAM-bound structure (3.5 Å distance). At the same time, the altered conformation of the methionine side chain in (*S,R*)-SAM would lead to steric clashes with L145 in the gating loop position seen in the (*S,S*)-SAM complex, which may be sufficient to push it to the open position. L145 occupies a similar position as I103 in *Ec*MAT (or L147 in *Mj*MAT), the residue found to reduce relative MTA formation from D-Met when replaced with alanine (see previous and next paragraph).

### *Ec*MAT I103A crystal structures reveal a key gating loop interaction

To gain insight into the reduced relative SAM formation from D-Met (assessed via MTA formation) observed for *Ec*MAT I103A, we also crystallised this variant in the presence of L-Met or D-Met and APPNP (Figure 3B). With L-Met, the protein crystallised in space group P6_1_22 with two monomers in the asymmetric unit, forming a tetramer through crystallographic symmetry. Both active centres are occupied with (*S,S*)-SAM and PPNP, and the model was refined to 2.1 Å resolution. Overall, the structure is highly similar to the wildtype protein (PDB 1rg9, Figure S1),^[34]^ with (*S,S*)-SAM being positioned in a nearly identical fashion. A difference is observed in the gating loop, which is fully resolved in the structure of the I103A mutant but does not adopt an α-helical structure in residues 104 to 109 as in the wildtype protein (Figure S6).

The structure obtained from co-crystallisation with D-Met showed some major differences. Here, the variant crystallised in space group P6_2_22 with one monomer per asymmetric unit, forming a tetramer through crystallographic symmetry, and the structure was refined to 2.3 Å resolution, with residues 102 to 106 of the gating loop unresolved, indicating high flexibility. (*S,R*)-SAM and PPNP are both bound to the active site and, similar to observations made for *Tk*MAT, the position and polar interactions of (*S,R*)-SAM are highly similar to those of (*S,S*)-SAM, which is again achieved by altering torsion angles in the methionyl moiety. These polar interactions involve E56 and D236* (* indicating the neighbouring protomer) with the amino group of the ligand, whereas Q99 contacts the carboxylate at 2.9 Å distance in (*S,S*)-SAM and apparently more weakly at 3.9 Å in (*S,R*)-SAM. Again, the altered conformation of (*S,R*)-SAM with respect to (*S,S*)-SAM may lead to clashes with the side chain at position 103, in particular with I103 as in the wildtype protein, but also in the I103A mutant. This incompatibility may lead to the disorder of residues 102 to 106 found in the crystal structure discussed here.

The structures compared here provide insight into the structural basis of L- and D-Met recognition and conversion by MATs. First, it is surprising that the polar interactions between the α-aminocarboxyl group of the methionyl moiety and the enzyme are apparently strong enough to force similar binding modes and positions despite opposite chirality at C_α_. The difference in stereochemistry is compensated by torsion angle and small positional adjustments that may lead to a less optimal attack of D-Met on ATP in SAM formation. More importantly, however, this appears to place the non-natural (*S,R*)-SAM product in a position incompatible with a closed conformation of the gating loop. Closing of this loop has been suggested to be a catalytic necessity in MAT enzymes, although the mechanistic underpinnings of this closing are still not fully understood. In support of this, earlier studies reported a decrease in catalytic efficiency when the loop was replaced by a polyglycine motif, confirming its importance in catalysis and suggesting that this importance is rooted in its ability to adopt an ordered structure and a potential concomitant gain in stability.^[39]^ The finding of the gating loop in an open position or even a partially disordered state in the (*S,R*)-SAM complexes may provide a structural explanation for the reduced acceptance of D-Met observed in the endpoint screening, since substantially less stabilisation would be achieved in binding the product of D-Met turnover. In the absence of an (*S,R*)-SAM complex for wildtype *Ec*MAT, this does, however, not explain the even lower relative MTA formation from D-Met of the *Ec*MAT I103A variant, and we can only speculate that the stabilisation gap between the apo enzyme and a product complex in this mutant is even larger than in the parental enzyme. It is also conceivable that I103 helps optimally position methionine for attack on ATP, which may in turn be impacted by the interaction between Q99 and the carboxylate of methionine. This interaction was clearly weaker in the (*S,R*)-SAM complex of *Ec*MAT I103A.

## Conclusion

Despite their sequence and structural similarities, MATs show large differences in their conversion of the two enantiomers of Met. All three domains of life contain representatives showing little or no detectable MTA formation with D-Met as well as enzymes that convert both Met enantiomers. The bacterial *Uu*MAT even showed higher relative MTA formation from D-Met than from L-Met after 20 h. However, these endpoint results cannot be directly used to quantify kinetic stereoselectivity and we will approach this question in a future study using selected MATs.

The structural characterisation we focused on in this work sheds new light on the long-standing question about the precise function and relevance of the MAT gating loop. Replacing the gating loop residue I117 with alanine in *Hs*MAT2A strongly reduced relative MTA formation from D-Met, despite its original intent to create additional space for larger alkyl residues in the active site (which was also successful). This trend also showed in *Ec*MAT with the I103A variant, and *Mj*MAT-L147A. That these residues are part of the gating loop suggests that alterations at this position may interfere with loop stabilisation in complexes formed from D-Met; this might explain the observed strongly reduced product formation starting from D-Met under the investigated conditions. Further, crystal structures of *Tk*MAT with D-Met are characterised by an open gating loop conformation despite ligand coordination, suggesting that the gating loop does not necessarily have to be closed for catalysis, contrary to earlier suggestions.^[39]^ To our knowledge, this is the first MAT structure with a fully occupied active site and an open gating loop. The D-methionyl moiety forms polar contacts identical to those of the L-methionyl moiety, leading to a twisted conformation of the aliphatic chain. This torsion most likely contributes to the discrimination of D-Met vs. L-Met, together with weakened loop stabilisation through L145. Similar conformational adaptations of bound ligands to maintain the positioning of functional groups in enzyme active sites have previously been observed for e.g. polyphosphate kinases.^[40]^ Structures of the *Ec*MAT I103A variant revealed similar features. The amine remains fixed in the complex obtained with D-Met, translating to altered torsion angles of the methionyl carbon chain and slight misplacement of the carboxyl group. Like in the *Tk*MAT structure, the gating loop remains open and even unstructured upon co-crystallisation in the (*S,R*)-SAM-occupied structure. Inspired by this structure, we hypothesise that two key factors contribute to the previously proposed important gating loop stabilisation in MAT catalysis,^[39]^ namely the interaction of Q99 with the methionyl carboxylate, and hydrophobic interactions of I103 with the methionyl moiety in *Ec*MAT. If only one of these factors is changed, the reaction is still catalysed, albeit with lower product formation. However, if both are changed, e.g. by combining the I103A variant with D-Met, the two key factors for gating loop stabilisation may be impaired, resulting in substantially reduced product formation. Originally, these variants were designed to accommodate larger alkyl groups for the biocatalytic synthesis of SAM analogues. It might be assumed that these variants do not accept the *R*-configuration at the analogues’ C_α_ as well, which would suggest that only the corresponding L-amino acid derived SAM epimer can be formed. This will have to be tested in future experiments.

In summary, stereochemical selectivity of MATs cannot be ignored. Depending on the MAT, D-Met can be utilised for (*S,R*)-SAM synthesis, while some MATs do not convert it. However, the reasons behind this discrimination in wildtype enzymes are not fully solved. All experiments hint towards a crucial role of interactions of methionine with the gating loop. Envisioned MAT variants enabling a (closed) gating loop conformation with (*S,R*)-SAM similar to that observed with (*S,S*)-SAM might therefore show improved (*S,R*)-SAM production. Such variants would be particularly relevant in light of our recent work showing that (*S,R*)-SAM can be accepted by a broad panel of SAM-utilising enzymes in subsequent reactions.^[20]^ Also, D-configuration at the C_α_ could provide an option as an orthogonal handle, i.e. as a distinguishing characteristic for an introduced orthogonal pathway running in parallel with the physiological (L-configuration-based) pathway. Molecular dynamics simulations including the gating loop might help to fully understand its role in both (*S,S*)-SAM and (*S,R*)-SAM synthesis. With our results, we lay the foundation for understanding and controlling stereoselectivity in MAT enzymes across all three domains, which might also inspire similar studies in other enzyme families.

## Acknowledgements

We thank the Rentmeister group (LMU Munich) for providing the pET28a_mjmat_L147A and the pRSET-A-HsMATIIA-I117A plasmid and the Bershtein group (Ben-Gurion University of the Negev, Israel) for providing the pET24a_uumat plasmid. We also thank Dr Désirée Popadić and Simone Fiderer (University of Freiburg) for cloning and initial work on *Mma*MAT and *Mj*MAT. This project was funded by the Deutsche Forschungsgemeinschaft (DFG, German Research Foundation, project No. 510974120 and 527572100).

1 The first stereo descriptor refers to the sulfonium ion, the second to the α-carbon. In the following, the indices will be omitted for clarity.

