## Supplemental Information for "One Binding Site, Two Diastereomers: Structural Insights into the Gating Loop of Methionine Adenosyltransferases"

### 1. Experimental and Methods

#### 1.1 Chemicals and Solvents

All chemicals were purchased in the highest purity available from chemical vendors if not stated otherwise. L-Met was purchased from Thermo Scientific Chemicals (formerly Alfa Aesar, Haverhill, Massachusetts, USA). D-Met, ATP, ADP, AMP, SAM, and MTA were purchased from Merck (formerly Sigma-Aldrich, Burlington, Massachusetts). Buffer salts and media for bacterial growth were purchased from Carl Roth (Karlsruhe, Germany).

#### 1.2 Sequence analysis

##### *1.2.1 Multiple sequence alignment*

Ten representative MAT sequences (Table S3) were aligned using MAFFT (v7.526). The L-INS-i strategy was applied (--localpair --maxiterate 1000), combining local pairwise alignments with iterative refinement to maximise accuracy. Pairwise sequence identities were calculated from this alignment as the percentage of identical residues among all positions without gaps in either sequence (Figure S3). The alignment was also used as input for phylogenetic tree reconstruction.

##### *1.2.2 Phylogenetic tree reconstruction*

The multiple sequence alignment of the ten MAT sequences was used to infer a maximum-likelihood phylogenetic tree with IQ-TREE 3 (v3.1.4). The LG+G4 substitution model was selected by ModelFinder according to the Bayesian information criterion. Branch support was assessed with 1,000 ultrafast bootstrap replicates (-B 1000). The tree was midpoint-rooted, and branches with bootstrap support below 95% were collapsed.

#### 1.3 Heterologous Protein Expression

Genes encoding *Ec*MAT, *Tk*MAT, and *Uu*MAT were available as pET28a or pET24a constructs (Table S3).[1] The plasmid encoding the *Mj*MAT L147A variant was kindly provided by the Rentmeister group (LMU Munich).[2] The genes for *Sc*MAT1 and *Sc*MAT2 were amplified by PCR from genomic DNA of *Saccharomyces cerevisiae* and cloned into a pET28a vector using InFusion cloning. The *E. coli* codon-optimised genes encoding *Cu*MAT, *Mj*MAT and *Mma*MAT were purchased from Thermo Fisher Scientific, amplified by PCR and cloned into a pET28a vector via InFusion cloning. For *Hs*MAT2A, a pRSET vector containing the gene for the *Hs*MAT2A variant I117A (Rentmeister group),[3] was altered by site-directed mutagenesis to yield pRSET_*hsmat2A*. Variants of *Ec*MAT were obtained by site directed-mutagenesis.

Primers used for cloning and site-directed mutagenesis are listed in Table S4. All vectors were confirmed by sequencing (Microsynth, Göttingen, Germany).

All enzymes were produced by heterologous expression in *E. coli* as described below, if not stated otherwise. Vectors encoding the respective gene were transformed into *E. coli* BL21 (DE3) Gold cells. *E. coli* BL21 Codon Plus (RIPL) cells were used for *Tk*MAT. A single colony was used to inoculate an overnight culture in LB medium or TB medium (*Tk*MAT) supplemented with the appropriate antibiotic (kanamycin or ampicillin, depending on the expression vector). The overnight culture was used to inoculate 400 mL of LB medium or TB medium (*Tk*MAT) supplemented with the respective antibiotic and incubated at 37 °C until an $OD_{600\ nm}$ of about 0.5 was reached. At this point, protein expression was induced by addition of isopropyl β-D-1-thiogalactopyranoside (IPTG) to a final concentration of 0.2 mM. The cultures were incubated for 16 h at 20 °C. Harvested cell pellets were suspended in lysis buffer [100 mM NaCl, 40 mM Tris-HCl pH 8.0, 10 % (*v*/*v*) glycerol] and lysed by sonication (Branson Sonifier 250, Emerson, USA). The proteins were purified from lysate by Ni-NTA affinity chromatography (Thermo Fisher Scientific, USA). The fraction containing the enzyme was desalted by size-exclusion chromatography on a PD-10 column (GE Healthcare Life Sciences, UK) using lysis buffer. Protein concentrations were determined by UV/vis absorption using a NanoDrop 2000 device (Thermo Fisher Scientific, USA). Enzyme purity was evaluated by SDS-PAGE. Enzymes were aliquoted, snap-frozen in liquid nitrogen and stored at -20 °C until use.

#### 1.4 MAT Assay

All MAT reactions were carried out in a final volume of 100 µL at 37 °C and 350 rpm for 20 h. 10 µM enzyme was incubated with 3 mM L-Met or D-Met, 3 mM ATP, 50 mM KCl and 20 mM $MgCl_2$ in 50 mM Tris-HCl buffer (pH 7.5). Reactions were stopped by addition of $HClO_4$ to a final concentration of 2.5% (*v/v*) and snap-frozen in liquid nitrogen. Samples were centrifuged at 17,700 rpm (Centrifuge 5427 R, Eppendorf SE, Hamburg, Germany) and analysed by HPLC. SAM formation was determined indirectly from its degradation product MTA after 20 h. Relative MTA formation was calculated as the integrated MTA peak area of each D-Met reaction divided by the mean MTA peak area of the L-Met reactions of the same enzyme (mean ± standard deviation). Residual SAM was also detected after 20 h, but its proportion relative to MTA was similar in the D-Met and L-Met reactions, and in some HPLC runs the SAM peak partially overlapped with the ATP/ADP peaks. Therefore, only MTA was quantified.

#### 1.5 HPLC Analysis

To analyse MAT assay samples, an ISAspher 100-5 C18 HPLC column (250 mm × 4 mm, ISERA GmbH, Düren, Germany) was used with an Agilent Technologies 1260 infinity II HPLC system (Santa Clara, California, USA). Mobile phase A was 40 mM sodium acetate buffer (pH 4.2), mobile phase B was acetonitrile (ACN). The gradient was as follows at a flow rate of 0.5 mL / min: 0–16 min 2% B to 30% B, 16–18 min 30% B, 18–20 min 30% to 2% B, 20–30 min 2% B. The injection volume was 10 µL, the detection wavelength 260 nm.[4]

#### 1.6 Crystal Structures

Crystallisation was carried out in 96-3 VLR IntelliPlates (Hampton Research, USA) using the vapour diffusion method. Screens were set up using a Crystal Gryphon crystallisation robot (Art Robbins Instruments) with 200 nL protein solution at 10 mg/mL and 200 nL reservoir solution at room temperature. Crystals were obtained after a few days in a co-crystallisation setup with 10 mM APPNP, 10 mM L-Met / D-Met, 50 mM KCl, and 20 mM $MgCl_2$ (Conditions: Table S2). After harvest, crystals were cryoprotected by adding 10% (v/v) (2*R*,3*R*)-2,3-butanediol.

Data collection was performed at DESY PETRA III (Deutsches Elektronen-Synchrotron, Hamburg, Germany) at the P11 beamline. All datasets were recorded at a temperature of 100 K. Data processing and analysis with the autoPROC toolbox[5] executing XDS[6], Pointless, and Aimless from the CCP4 software suite.[7] Phasing was achieved by molecular replacement in PHASER[8] with the *Ec*MAT structure (PDB code: 1RG9), and refinement involved alternating rounds of manual adjustments in COOT[9] and minimisation with phenix.refine of the PHENIX software suite.[10] Data collection and refinement statistics are listed in Table S1.

### 2. Supporting Tables

**Table S1:** X-ray data collection and refinement statistics.

| **Structure** | TkMAT + L-Met, APPNP | TkMAT + D-Met, APPNP | EcMAT I103A + L-Met, APPNP | EcMAT I103A + D-Met, APPNP |
| --- | --- | --- | --- | --- |
| PDB code: | 9SUP | 9SQ1 | 9SUW | 9SV9 |
| **Data collection** | | | | |
| Beamline | DESY PETRA III, P11 | DESY PETRA III, P11 | DESY PETRA III, P11 | DESY PETRA III, P11 |
| Wavelength (Å) | 1.03 | 1.03 | 1.03 | 1.03 |
| Space group | C2 | C2 | $P6_122$ | $P6_222$ |
| Cell dimensions | | | | |
| $a$, $b$, $c$ (Å) | 134.91, 58.87, 236.88 | 134.77, 58.99, 236.26 | 122.23, 122.23, 287.64 | 125.31, 125.31, 141.98 |
| $\alpha$, $\beta$, $\gamma$ (°) | 90.00, 104.30, 90.00 | 90.00, 104.32, 90.00 | 90.00, 90.00, 120.00 | 90.00, 90.00, 120.00 |
| Resolution (Å)[a] | 67.40 – 2.66 (2.71 – 2.66) | 114.46 – 2.11 (2.15 – 2.11) | 99.34 – 2.09 (2.13 – 2.09) | 141.98 – 2.30 (2.39 – 2.30) |
| $R_{merge}$ (%)[a] | 18.0 (123.1) | 14.3 (80.0) | 27.6 (496.9) | 11.7 (181.1) |
| $R_{pim}$ (%)[a] | 8.0 (54.1) | 5.8 (32.4) | 4.4 (82.2) | 1.9 (33.1) |
| $I/\sigma I$[a] | 6.3 (2.5) | 7.6 (2.2) | 14.4 (1.2) | 24.8 (2.7) |
| Completeness (%)[a] | 98.6 (99.1) | 98.9 (99.6) | 100 (100) | 100.0 (100.0) |
| Redundancy[a] | 5.5 (5.3) | 7.0 (7.0) | 40.5 (37.1) | 38.9 (30.2) |
| $CC_{1/2}$ (%)[a] | 98.8 (55.8) | 99.3 (92.5) | 99.6 (50.9) | 99.5 (69.6) |
| **Refinement** | | | | |
| Resolution (Å) | 64.0 – 2.66 | 67.33 – 2.11 | 99.34 – 2.09 | 62.66 – 2.30 |
| | (2.78 – 2.66) | (2.18 – 2.11) | (2.17 – 2.09) | (2.38 – 2.30) |
| No. reflections | 51663 (5088) | 102796 (10148) | 75579 (7410) | 29700 (2916) |
| $R_{work}$ (%) | 18.53 (24.11) | 19.40 (25.65) | 17.64 (25.79) | 20.26 (35.48) |
| $R_{free}$ (%) | 23.65 (33.18) | 23.64 (28.84) | 19.86 (25.50) | 22.48 (35.62) |
| No. atoms (non-H) | 12699 | 13210 | 6157 | 2964 |
| Protein | 12525 | 12612 | 5889 | 2929 |
| Ligand/ion | 25 | 35 | 13 | 4 |
| Water | 149 | 563 | 255 | 31 |
| B-factors ($Å^2$) | 44 | 44 | 47 | 71 |
| Protein | 44 | 44 | 47 | 71 |
| Ligand/ion | 52 | 62 | 40 | 71 |
| Water | 34 | 38 | 44 | 54 |

| | | | | |
|---|---|---|---|---|
| R.m.s deviations | | | | |
| Bond lengths (Å) | 0.002 | 0.002 | 0.004 | 0.002 |
| Bond angles (º) | 0.55 | 0.58 | 0.78 | 0.62 |
| Ramachandran statistics (%) | | | | |
| Favored | 97.69 | 98.07 | 97.76 | 97.30 |
| Allowed | 1.94 | 1.93 | 2.24 | 2.70 |
| Outliers | 0.37 | 0.00 | 0.00 | 0.00 |
| Clashscore (MolProbity) | 1.55 | 1.54 | 1.63 | 2.59 |

[a]Values for the highest resolution shell are shown in parentheses

**Table S2:** Crystallisation conditions.

| **Structure** | TkMAT + L-Met, APPNP | TkMAT + D-Met, APPNP | EcMAT I103A + L-Met, APPNP | EcMAT I103A + D-Met, APPNP |
|---|---|---|---|---|
| PDB code: | 9SUP | 9SQ1 | 9SUW | 9SV9 |
| Precipitants/Salts | 20 % ethylene glycol | 25 % ethylene glycol | 18.89 % ethylene glycol | 19.00 % ethylene glycol |
| | 10 % Polyethylene glycol 8,000 | 10 % Polyethylene glycol 8,000 | 7.22 % Polyethylene glycol 8,000 | 7.20 % Polyethylene glycol 8,000 |
| | 0.04 M Lithium acetate | 0.04 M Lithium acetate | 0.029 M Lithium sulfate | 0.029 M Lithium sulfate |
| Buffer | 0.1 M Tris | 0.1 M Tris | 0.1 M Tris | 0.1 M Tris |
| pH | 8.5 | 8.5 | 8.67 | 7.22 |

**Table S3:** Overview of MAT enzymes used in this study, including UniProt accession, enzyme name, source organism, taxonomic domain, and plasmid.

| **UniProt ID** | **Enzyme name** | **Source organism** | **Domain** | **plasmid** |
|---|---|---|---|---|
| P54419 | *Bs*MAT | *Bacillus subtilis* | Bacteria | pET28a(+)_bsmat |
| A0ABM9XK24 | *Uu*MAT | *Ureaplasma urealyticum* | Bacteria | pET24a(+)_uumat |
| P0A817 | *Ec*MAT | *Escherichia coli* | Bacteria | pET28a(+)_ecmat |
| A0A0H5C8F2 | *Cu*MAT | *Cyberlindnera jadinii (formerly Candida utilis)* | Eukaryota | pET28a(+)_cumat |
| P10659 | *Sc*MAT1 | *Saccharomyces cerevisiae* | Eukaryota | pET28a(+)_scmat1 |
| P19358 | *Sc*MAT2 | *Saccharomyces cerevisiae* | Eukaryota | pET28a(+)_scmat2 |
| P31153 | *Hs*MAT2A | *Homo sapiens* | Eukaryota | pRSET-A_hsmat2A |
| Q5JF22 | *Tk*MAT | *Thermococcus kodakarensis* | Archaea | pET28a(+)_tkmat |
| P0CW62 | *Mma*MAT | *Methanococcus maripaludis* | Archaea | pET28a(+)_mmamat |
| Q58605 | *Mj*MAT | *Methanocaldococcus jannaschii* | Archaea | pET28a(+)_mjmat |

**Table S4:** Oligonucleotides used for cloning and for site-directed mutagenesis. Sequences are given in 5′ to 3′ direction.

| Name | Sequence 5’ to 3’ |
| --- | --- |
| cumat_fwd | CCGCGCGGCAGCCATATGAGCGCAGCAGCAGAA |
| cumat_rev | AGTGCGGCCGCAAGCTTAAAATTTCAGCGGTTTCGGCTGT |
| scmat1_fwd | CCGCGCGGCAGCCATATGGCCGGTACATTTTTATTCACT |
| scmat1_rev | AGTGCGGCCGCAAGCTTAGAACTTCAAAGTCTTAGGCTTT |
| scmat2_fwd | CCGCGCGGCAGCCATATGTCCAAGAGCAAAACTTTC |
| scmat2_rev | AGTGCGGCCGCAAGCTTAAAATTCCAATTTCTTTG |
| mmamat_fwd | CGCGCGGCAGCCATATGGCCAACATTGTTGTGAAACGT |
| mmamat_rev | GTGCGGCCGCAAGCTTAAAAGGTGGTAACATTACCGCT |
| ecmat_I103A_fwd | TCCTGACGCCAACCAGGGCGTTGACCGT |
| ecmat_I103A_rev | TGGTTGGCGTCAGGAGACTGTTTGCCGATAGC |
| mjmat_fwd | TATATATACATATGCGCAACATCATCGTG |
| mjmat_rev | TATATATAAAGCTTTTAAAAGGTGGTCACT |
| HsMAT2A_wt_fwd | CCCCGATATTGCCCAGGGAGTCCACCTG |
| HsMAT2A_wt_rev | CTGGGCAATATCGGGGCTCTGCTGCCTC |

### 3. Supporting Figures

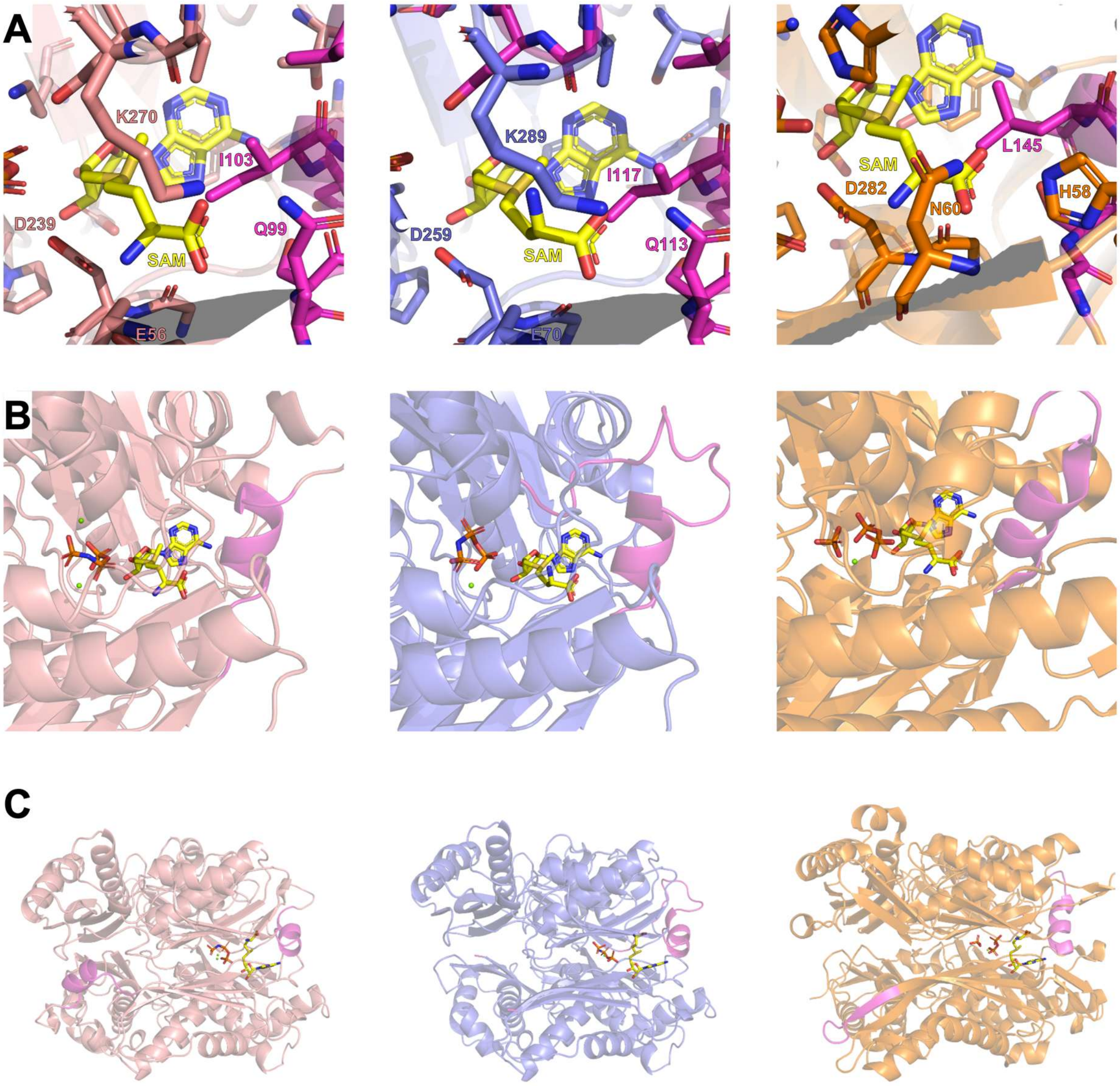

**Figure S1:** Overview of structures from all three domains of life. *Ec*MAT (1rg9, red), *Hs*MAT2A (4ndn, blue), and MAT from *Sulfolobus solfataricus* (4l7i, orange) were chosen to represent bacteria, eukarya, and archaea, respectively.[11,12] (A) Detail view of the active sites of the different MATs. (B) All MATs possess a flexible gating loop that has been described to adopt different conformations. (C) All MATs form disk-like monomers that form homodimers. Two active sites are located in the dimer interface.

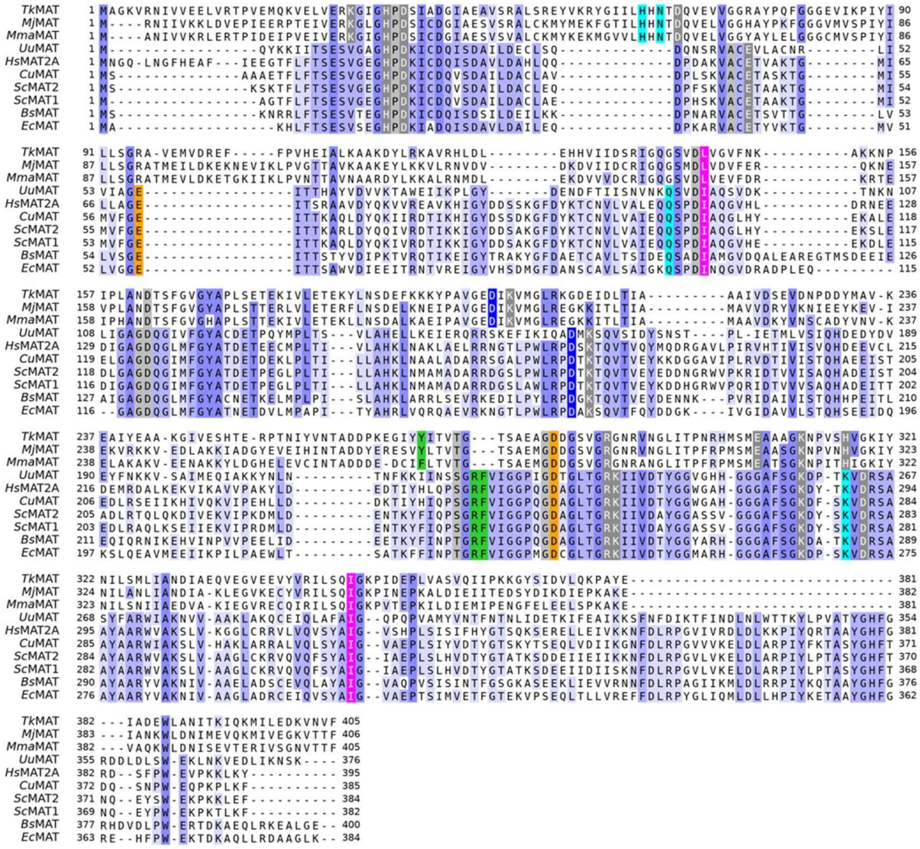

**Figure S2:** Multiple sequence alignment of the MATs used in this study, created with MAFFT. Conserved residues are highlighted in shades of blue. Residues interacting with different functional groups of SAM are highlighted as follows: carboxyl – light blue; methionyl amine – orange; methyl – magenta; ribosyl – dark blue; adenyl – green. Other residues within 4 Å of SAM are highlighted in grey.

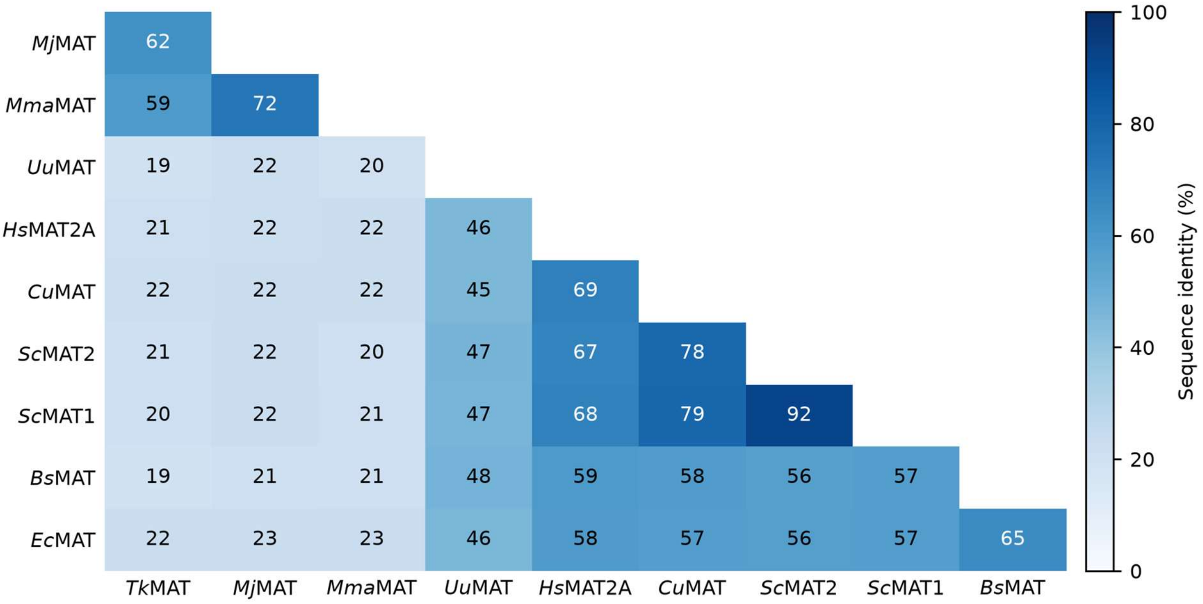

**Figure S3:** Pairwise sequence identity (%) of the MATs investigated in this study, calculated from the MAFFT alignment shown in Figure S2.

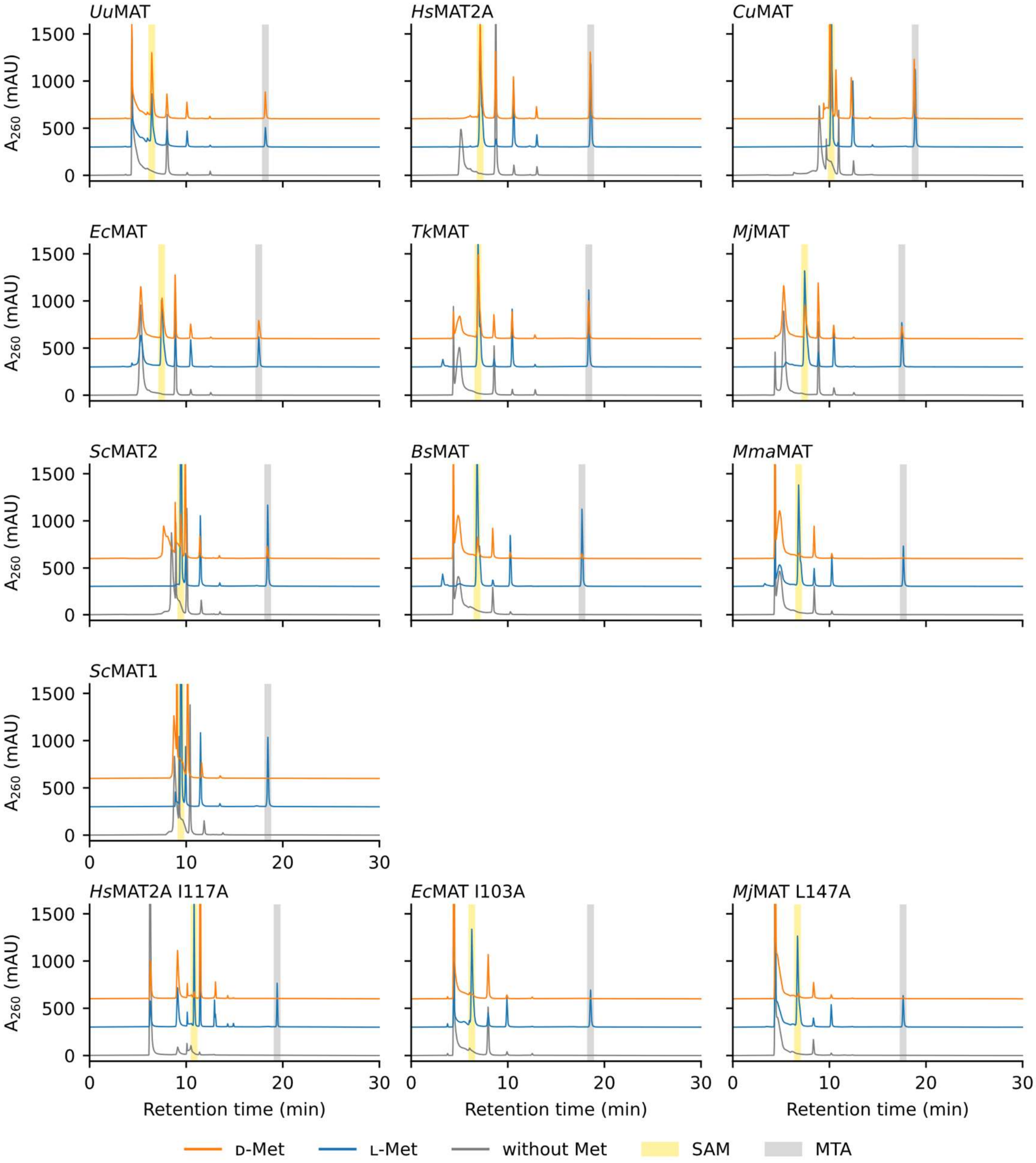

**Figure S4:** Chromatograms (representative examples) of all tested enzymes. All traces show reactions with 3 mM ATP and either 3 mM L-Met (blue), 3 mM D-Met (orange), or no Met controls (grey). All reactions were incubated for 20 h. The yellow shaded region marks the peak for SAM, the grey shaded region the peak for MTA. Y-axis set-off: 300 mAU.

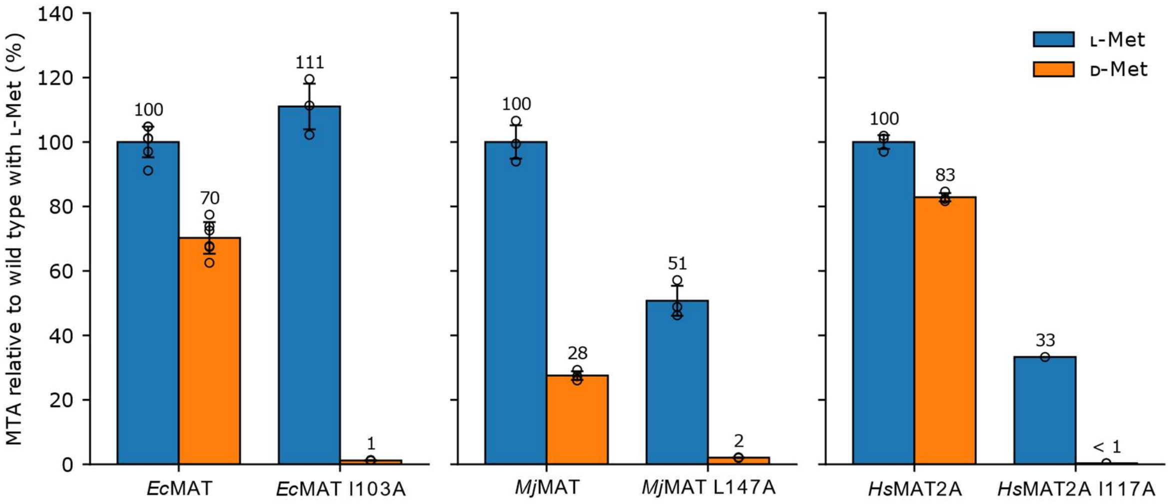

**Figure S5:** MTA formation of the wild-type MATs and their gating loop variants with ʟ-Met (blue) and ᴅ-Met (orange) after 20 h. Integrated MTA peak areas are given relative to the mean MTA formation of the respective wild type with ʟ-Met (100%). Bars show mean ± standard deviation; circles show individual reactions; numbers above the bars show the mean. The gating loop variants *Ec*MAT I103A, *Mj*MAT L147A and *Hs*MAT2A I117A retain activity with ʟ-Met (111%, 51% and 33% of the wild type) but form almost no MTA from ᴅ-Met (1.2%, 2.1% and 0.3%), whereas the corresponding wild types form 70%, 28% and 83%.

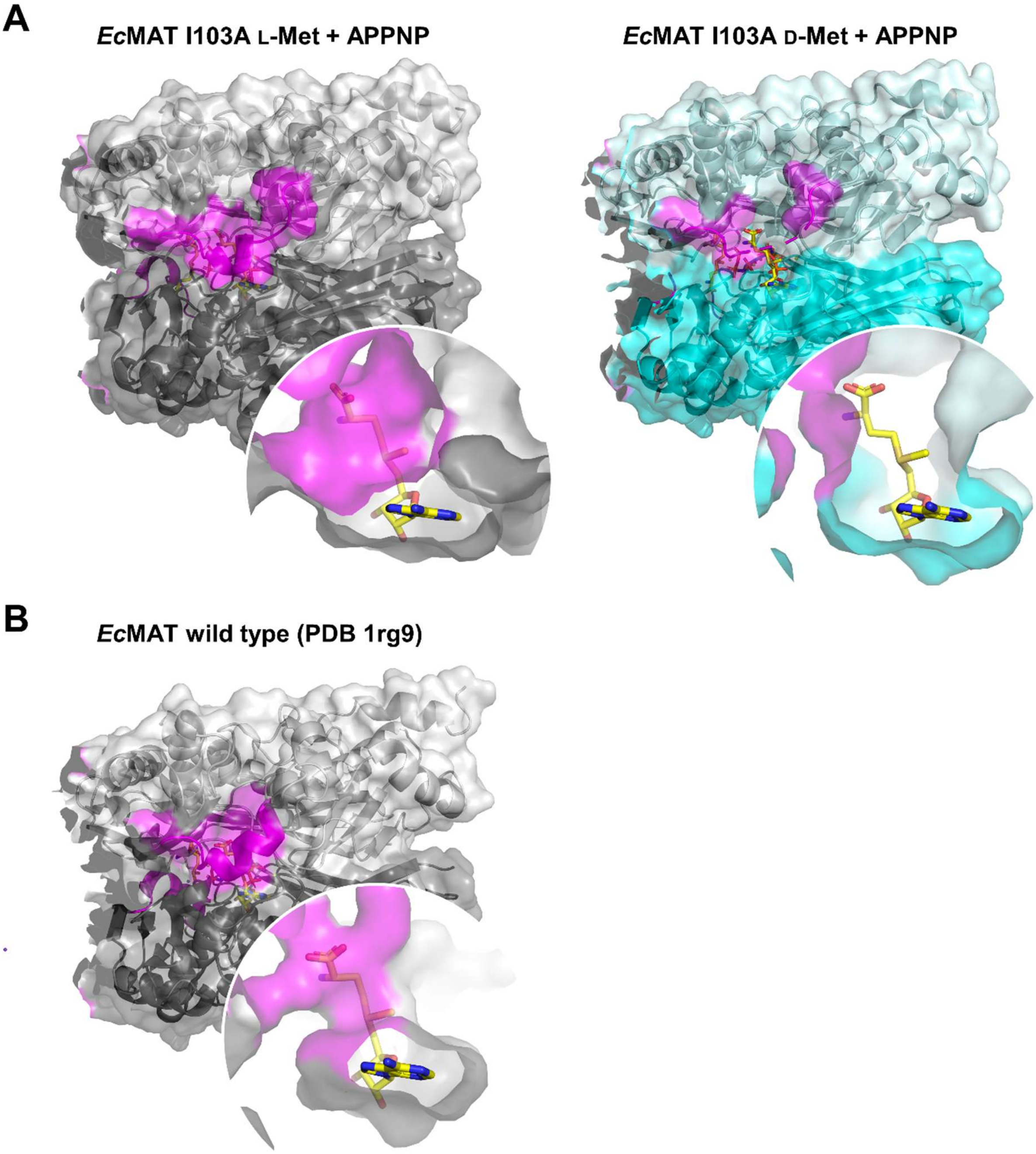

**Figure S5:** (A) Crystal structures of *Ec*MAT I103A co-crystallised with L-Met and APPNP (grey) and co-crystallised with D-Met and APPNP (cyan). The gating loops are highlighted in magenta. (B) Structure of *Ec*MAT wild type co-crystallised with L-Met and APPNP (PDB 1rg9).[11] The gating loop is more organised in this structure compared to the I103A variant.
